# Insights into Colonization Dynamics of Human Gut with *C. auris* and *C. albicans*

**DOI:** 10.64898/2026.12.08.772276

**Authors:** Alexandra Löwe, Sebastian Reusch, Charlotte Schwister, Christian Klotz, Katharina Jahn, Volker Rickerts, Nils Körber

**Affiliations:** Image Analysis, Centre for Artificial Intelligence in Public Health Research, Robert Koch Institute, Berlin, Germany; Mycotic and Parasitic Agents and Mycobacteria, Robert Koch Institute, Berlin, Germany; ^3^Biomedical Data Science, Department of Mathematics and Computer Science, Freie Universität Berlin, Germany

## Abstract

Fungal infections caused by *Candida* are a global health concern. Invasive systemic infections, referred to as candidiasis, are endogenous infections predominantly caused by *Candida albicans* (*C. albicans*), a well-characterized opportunistic pathogen and member of the human microbiota at several body sites, including the gastrointestinal (GI) tract.

Increasingly, infections caused by *Candida auris* (*C. auris*, also known as *Candidozyma auris*), an environmental opportunistic fungal pathogen, are being reported in patients at risk of candidiasis. This fungus has gained attention due to its rapid global spread, hospital outbreaks, and potential for multidrug resistance. Skin colonization with *C. auris* is well described in hospitalized humans, whereas additional niches within the host are less well understood. The GI tract represents a possible niche that may serve as a reservoir for skin colonization and endogenous infections, potentially complicating eradication efforts.

We present an experimental workflow based on human intestinal organoid-derived monolayer (ODM) cultures to study mono- and co-colonization with *C. albicans* and *C. auris*. The duodenum-derived intestinal epithelial monolayers enable real-time observation of colonization dynamics. Additionally, we designed a species-specific fluorescence *in situ* hybridization (FISH) probe for *C. auris*. In combination with a previously published *C. albicans*-specific probe, this enables species-resolved visualization within mixed fungal communities.

We observed proliferation of both *Candida* species and the development of virulence-associated morphological transitions together with maintenance of ODM barrier function.Crucially, both fungal species were observed to co-aggregate, highlighting a potential synergistic interaction between them.

**IMPORTANCE:** This workflow provides a human *in vitro* platform to investigate duodenum-derived intestinal epithelial barrier behavior and colonization dynamics of clinically important *Candida* species. Our findings demonstrate that *C. auris* can proliferate and persist on human intestinal epithelial monolayers, supporting the GI tract as a potential niche that warrants further investigation. In addition, co-colonization with *C. albicans* provides the opportunity to study potential interspecies interactions. This approach may be extended to investigate fungal colonization in the context of the resident intestinal microbiota and to isolate distinct fungal morphotypes for subsequent functional studies. Furthermore, the model may facilitate testing of antifungal or other decolonization strategies aimed at reducing intestinal *C. auris* colonization and thereby potentially limiting transmission.

## 1 INTRODUCTION

*Candida* are opportunistic fungal pathogens that commonly colonize humans. In particular, *Candida albicans* (*C. albicans*) is widely present as a commensal organism within human microbiomes (Lopes and Lionakis, 2022; Hallen-Adams and Suhr, 2017). A key virulence mechanism of *C. albicans* is its ability to switch between yeast and filamentous morphologies (Sprague, Schille, Lange, et al., 2025).

*Candida auris* (*C. auris*, also referred to as *Candidozyma auris*) is an emerging fungal pathogen that was first characterized in 2009 (Satoh et al., 2009). Genetically distinct clonal populations have been identified on multiple continents (Lockhart et al., 2017), raising questions about its origin and emergence. Environmental adaptation, potentially linked to climate change, has been proposed as a contributing factor (Casadevall, Kontoyiannis, and Robert, 2019). Skin represents a major site of *C. auris* colonization in humans (Proctor, Drummond, et al., 2023; Proctor, Dangana, et al., 2021; Zhu et al., 2020). However, the occurrence of intermittent outbreaks has highlighted the need to identify additional potential reservoirs (Proctor, Sansom, et al., 2025; Schelenz et al., 2016). The gut has been proposed as a possible reservoir for endogenous infections and recurrent skin colonization (Proctor, Sansom, et al., 2025; Jeffery-Smith et al., 2018; Piatti et al., 2022). In addition, frequent resistance to multiple antifungal agents (Kean and Ramage, 2019) and persistence in healthcare environments contribute to the global health relevance of *C. auris*. Bloodstream infections caused by *C. auris* are associated with reported mortality rates ranging from 40% to 60% (Kim, Cha, and Bahn, 2024), leading international health organizations to classify both pathogens as critical priority and to call for intensified research efforts (World Health Organization, 2022; *Drug-resistant fungus Candidozyma auris confirmed to spread rapidly in European hospitals: ECDC calls for urgent action* n.d.).

Interactions between *Candida* species may influence disease outcomes. Previous studies indicate that co-infections involving *C. albicans* and *C. auris* can result in higher lethality than infections caused by *C. auris* alone (Janeczko and Skrzypek, 2025). Whether *C. auris* and *C. albicans* share niches within the human host, thereby providing opportunities for interaction, remains poorly understood.

To date, investigations of *Candida* infections have relied primarily on immortalized cell culture systems, isolated immune cells (C. J. Johnson et al., 2018), animal models (Kean, Brown, et al., 2020; Huang et al., 2021), or human skin models derived from full-thickness punch biopsies (Eix et al., 2022). Although these systems have provided important insights, they have limitations for simultaneously observing live colonization dynamics, epithelial barrier responses, and mixed-species spatial organization. Commonly used analytical approaches such as DNA sequencing, biochemical assays, or MALDI-TOF mass spectrometry (Garcia-Bustos, Cabanero-Navalon, et al., 2021; Fang et al., 2023) enable species identification but provide limited spatial information on fungal organization, morphology, and aggregation during mono- or co-colonization (Garcia-Bustos, Cabanero-Navalon, et al., 2021).

Adult stem cell-derived organoid-based systems have already been used to model host-pathogen interactions, including *Giardia duodenalis* (Holthaus, Kraft, et al., 2022), to investigate responses to Candidalysin (Morelli and Queiroz, 2025), or in combination with heat-inactivated fungal cells (Cohen-Kedar et al., 2023). However, their use for live *Candida* mono- and co-colonization, particularly involving *C. auris*, has not yet been explored.

Here, we developed an integrated experimental workflow based on human duodenum-derived intestinal organoid-derived monolayers (ODMs) to investigate mono- and co-colonization by *C. albicans* and *C. auris*. We combined previously established human-derived duodenal ODMs with live-cell imaging, epithelial barrier measurements, and fluorescence *in situ* hybridization (FISH) using differentially labeled probes. This workflow enables time-resolved observation of fungal colonization dynamics together with end-point analysis of species-specific spatial organization.

We demonstrate that both *C. albicans* and *C. auris* proliferate under ODM-compatible conditions without inducing barrier collapse. An increase in transepithelial electrical resistance (TEER) in the presence of fungal cells suggests an epithelial response to colonization. Both species displayed virulence-associated morphological transitions, while species-specific end-point FISH resolved the spatial distribution of both *Candida* species during co-colonization.

## 2 MATERIALS AND METHODS

### 2.1 Intestinal organoid-derived monolayers

A previously established, well-characterized human duodenal organoid line was used (Holthaus, Kraft, et al., 2022). ODMs were prepared as described in the protocol by Warschkau et al. (Warschkau et al., 2022). Briefly, routine organoid/spheroid cultures were maintained in organoid growth medium (Supplementary Table S1) and embedded in extracellular matrix (ECM) (Cultrex Reduced Growth Factor Basement Membrane Extract Type 2, Bio-Techne, Minneapolis, MN, USA). Aliquots of 40–50 *µ*L of ECM-cell mixture were seeded per well in flat-bottom 24-well tissue-culture plates (TPP Techno Plastic Products AG, Trasadingen, Switzerland) and incubated at 37 °C for 30 min to allow ECM solidification. Subsequently, 500 *µ*L of pre-warmed growth medium was added to each well and cultures were maintained at 37 °C with medium changes every other day. Organoid cultures were passaged once per week.

ODMs were prepared on cell culture inserts (24-well format, PET clear, 0.4 *µ*m pore size, 0.3 cm^2^ growth area; cellQART, SABEU GmbH & Co. KG, Northeim, Germany) coated overnight at 4 °C with 150 *µ*L ECM diluted 1:20 in cold Advanced DMEM/F-12 (Gibco, Thermo Fisher Scientific, Paisley, United Kingdom) supplemented with penicillin/streptomycin (P/S). Prior to cell seeding, inserts were equilibrated at 37 °C for 30 min and the coating solution was discarded. ECM-embedded organoids were harvested by mechanical dissociation from the matrix and collected in cold Advanced DMEM/F-12. After centrifugation (500 *×* g, 5 min, 4 °C), spheroids were enzymatically dissociated in TrypLE Express (Gibco, Thermo Fisher Scientific, Paisley, United Kingdom) containing 10 *µ*M ROCK inhibitor Y-27632 (AbMole BioScience, Houston, TX, USA) for 2–5 min at 37 °C, followed by mechanical disruption using a blunt 18 G needle. Cells were washed with Advanced DMEM/F-12 (500 *×* g, 5 min, 4 °C) and cell pellets were resuspended in ODM-differentiation medium (Supplementary Table S2) containing 10 *µ*M Y-27632. Approximately 2.5*×*10^5^ cells were seeded per coated insert and 500 *µ*L of ODM-differentiation medium containing 10 *µ*M Y-27632 was added to each well. After one day, the medium was replaced with ODM-differentiation medium without Y-27632 and subsequently exchanged every other day.

Monolayer formation was assessed by manual transepithelial electrical resistance (TEER) measurements. For measurement, the plate containing ODMs was placed on a heating plate maintained at 37 °C. The chopstick electrode of a digital voltohmmeter (Millicell ERS 3.0, Merck KGaA, Darmstadt, Germany) was placed in the well containing the cell culture insert and the measurement was recorded once the value had stabilized. Measurements were performed for each ODM-containing insert. Following measurement, the plate was returned to the incubator.

### 2.2 Inoculation of organoid-derived monolayers with *Candida* cells

*C. albicans* (SC 5314, kindly provided by Bernhard Hube, Leibniz-HKI, Jena, Germany) and *C. auris* (RKI 22-0030) were grown on yeast peptone dextrose (YPD) agar. After inoculation, agar plates were incubated at 37 °C for 2 days and subsequently stored at 4 °C.

Growth kinetics in ODM-specific medium were monitored over three days using a Tecan Sunrise plate reader (Tecan, Männedorf, Switzerland). Fungal suspensions were prepared from 2–3 YPD-grown colonies in 0.85% NaCl/0.05% Tween 20, counted using a C-Chip disposable hemocytometer (Neubauer Improved DHC-N01, ROTH SELECTION, Karlsruhe, Germany) and adjusted to 25 cells/*µ*L in pre-warmed ODM-specific medium. For each condition, 200 *µ*L per well was dispensed into flat-bottom, clear 96-well tissue-culture plates (TPP Techno Plastic Products AG, Trasadingen, Switzerland). Measurements were performed in three independent biological replicates at 37 °C for three days using the following settings: absorbance at 600 nm, measurement interval of 10 min, centered measurements with high shaking and 180 s of shaking between measurements. Technical replicate wells were averaged within each biological replicate. Additional CO_2_ supplementation was not available during plate-reader measurements. In contrast, subsequent colonization experiments with ODMs were performed under 5% CO_2_ to maintain the pH of the ODM-specific medium.

OD_600_ values were baseline-corrected by subtracting the corresponding mean mock value within each biological replicate. Exponential growth phases were determined separately for each replicate by rolling-window linear regression of ln(OD_600_) versus time using 20-point windows. Windows with OD_600_ > 0.03, *R*^2^ *≥* 0.97 and slopes *≥* 75% of the maximum slope were classified as exponential. Adjacent qualifying windows were merged and mean start and end points were calculated across biological replicates.

For inoculation of ODMs with either *C. albicans* or *C. auris*, 2-3 individual colonies were collected from YPD agar plates and resuspended in 500 *µ*L 0.85% NaCl/0.05% Tween 20. Subsequently, 20 *µ*L of the suspension was transferred to 20 mL of YPD medium. Cultures were incubated at 37 °C with continuous shaking at 200 rpm for 24 h. Overnight cultures were centrifuged at 750 *×* g for 5 min and the resulting cell pellets were washed and resuspended in phosphate buffered saline (PBS). Cells were counted using a C-Chip disposable hemocytometer (Neubauer Improved DHC-N01, ROTH SELECTION, Karlsruhe, Germany) and adjusted to a concentration of 25 cells/*µ*L in ODM-specific medium. The apical medium was removed from ODM-containing cell culture inserts and replaced with 400 *µ*L of fungal suspension, corresponding to an estimated MOI of 0.1.

### 2.3 Automated impedance spectroscopy

Impedance spectroscopy was automatically performed using a cellZscope3 system (nanoAnalytics GmbH, Münster, Germany) to monitoring barrier behaviour throughout the experiment. Cell culture inserts carrying ODMs inoculated with *Candida*, uninoculated control ODMs, or ODMs treated with staurosporine as positive control for barrier breakdown (Belmokhtar, Hillion, and Ségal-Bendirdjian, 2001) were used (1 *µ*M final concentration; AdipoGen Life Sciences, Füllinsdorf, Switzerland). The cellZscope3 was assembled according to the manufacturer’s instructions and pre-warmed to 37 °C. Cell culture inserts carrying the ODMs were transferred to the cellZscope3 wells and 1200 *µ*L of medium was added to the basolateral compartment. The device was returned to the incubator and measurements were performed at 37 °C and 5% CO_2_. Impedance spectra were recorded every 15 min for three days over a frequency range of 1 Hz to 100 kHz. TEER values were calculated automatically by the instrument software based on the growth area of the cell culture inserts. As a technical control, *C. albicans* and *C. auris* were cultivated on cell culture inserts without epithelial cells under otherwise identical conditions to assess whether fungal biomass alone affected impedance-based TEER measurements.

### 2.4 Live-cell imaging

For live-cell imaging and quantification of fungal coverage (Figure 3), Calcofluor white (CFW) (Sigma-Aldrich, St. Louis, MO, USA) was added directly to the apical ODM-specific medium at a final concentration of 1 *µ*g/mL (1:1000 dilution of a 1 mg/mL stock solution), allowing fungal cells to be visualized throughout cultivation. For morphology analysis during co-colonization (Figure 4), only *C. albicans* cells were pre-stained with CFW for 30 min at 37 °C and subsequently washed twice with PBS. The pre-stained *C. albicans* cells were then mixed with unstained *C. auris* and used to inoculate ODMs.

Live-cell imaging of the colonization process was performed using a Mica imaging system in widefield mode with LAS X software (Leica Microsystems, Wetzlar, Germany). The incubation chamber was maintained at 37 °C, 5% CO_2_ and 63% relative humidity. Plates containing inoculated ODMs were transferred to the incubation chamber and an overview image was acquired before selecting individual imaging positions. Five wells per condition were analyzed, with one field of view (FoV) selected per well. Z-stack limits were adjusted according to the height of the respective inoculated ODM and a focus map was generated using LAS X software. Brightfield images were acquired using a Leica HC PL FLUOTAR 10*×*/0.32 NA objective. Live-cell imaging was performed for three days with an acquisition interval of one imaging cycle per hour. For quantitative analysis of fungal colonization, a custom Python script was used. Briefly, fluorescence images were Gaussian filtered and corrected for uneven illumination. Image noise was estimated from a Gaussian-filtered residual using the median absolute deviation. *Candida*-positive signal was defined as background-corrected fluorescence > 4 *×* estimated noise and quantified as the percentage of positive pixels relative to the total image pixels. Values from five technical replicates per condition, corresponding to five individual wells with one FoV per well, were summarized as mean *±* SD.

### 2.5 Fluorescence *in situ* hybridization (FISH)

For design of the *C. auris* FISH probe, 18S rRNA sequences of *C. auris* (NG_073563) and *C. albicans* (XR_002086442), together with the 18S rRNA sequence of *S. cerevisiae*, were aligned to identify suitable regions for differential hybridization. To maximize probe accessibility, candidate target regions corresponding to accessibility classes I and II previously defined for *S. cerevisiae* were prioritized (Behrens et al., 2003). The target sequence for Cau651e was selected and reverse-complemented to generate the oligonucleotide probe (Supplementary Table S3). The probe was synthesized and labeled with Cy3 by Eurofins Genomics (Ebersberg, Germany).

For *C. albicans*, the previously published Can317-Cy5 FISH probe was used (Rickerts et al., 2011). The probe was synthesized by Eurofins Genomics (Ebersberg, Germany). Probe specificity under the applied experimental conditions was evaluated using *C. albicans* and *C. auris* cells grown in YPD medium and harvested after 15 h and 18 h, respectively. The newly designed Cau651e probe was evaluated by hybridization with both species. The universal eukaryotic probe EUK516 was used as a positive control (Supplementary Figure S5).

For probe validation in liquid cultures, fungal cells were transferred to 50 mL tubes and centrifuged at 4,000 *×* g for 5 min. The supernatant was discarded and the cell pellet was resuspended in 20 mL PBS. Cells were centrifuged again at 750 *×* g for 5 min and subsequently fixed in 4% PFA for 30 min at room temperature. Cells were washed three times with PBS and stored in 50% ethanol at 4 °C. For hybridization, 10 *µ*L of each sample was transferred to a microscope slide (Specialty Printed Microscope Slides, 8 Well, 6 mm, numbered; Epredia, Dreieich, Germany) and dried on a heat block. Subsequently, 10 *µ*L of hybridization buffer (Supplementary Table S4) containing 0.2 *µ*L each of the respective probe and DAPI for DNA staining (50ng/*µ*L stock solutions, DAPI: Abcam, Cambridge, United Kingdom) was added. Samples were covered with a coverslip and incubated for 24 h at 50 °C, or at 58 °C for the Cau651e probe, in a humidified chamber. Slides were then immersed in cold 5*×* SET (Supplementary Table S5) and washed three times with 0.2*×* SET for 10 min at 3 °C below the respective hybridization temperature in the dark. Finally, slides were immersed in demineralized water, dried, mounted using non-hardening VECTASHIELD Antifade Mounting Medium (H-1000-10; Vector Laboratories, Newark, CA, USA), covered with a coverslip and sealed with nail polish.

FISH of colonized ODMs was performed after incubation and live-cell imaging as described above. Apical and basolateral media were carefully removed and ODMs were fixed with 400 *µ*L of 4% PFA in the apical compartment and 500 *µ*L in the basolateral compartment for 30 min at 37 °C. After fixation, ODMs were washed three times with PBS. Subsequently, 200 *µ*L of hybridization buffer containing 4 *µ*L each of respective probe (Supplementary Table S4) and 4*^′^*,6-diamidino-2-phenylindole (DAPI) (50ng/*µ*L stock solutions) was added to the apical compartment. A previously described panfungal PNA probe labeled with Cy3 was used as a positive control (Shinozaki et al., 2011). The sequences of all probes are listed in Supplementary Table S3. Plates were incubated for 24 h at 50 °C, or at 58 °C for the Cau651e probe, in a dark, humidified chamber. Hybridization buffer was removed and hybridization was stopped by adding 400 *µ*L of cold 5*×* SET to the apical compartment. Samples were subsequently washed three times with pre-warmed 0.2*×* SET for 10 min at 3 °C below the respective hybridization temperature. For co-cultures, hybridization was first performed with the Cau651e probe, followed by washing and a second hybridization with the Can317 probe. Finally, hybridized ODMs were excised from the inserts and mounted on glass slides using non-hardening Fluoromount-G (SouthernBiotech, Birmingham, AL, USA), covered with a coverslip and sealed with nail polish.

Fluorescence microscopy was performed using a ZEISS Axio Imager Z1 (Carl Zeiss Microscopy GmbH, Jena, Germany) equipped with an EC Plan-Neofluar 40*×*/1.30 NA oil-immersion objective. Exposure times were selected based on preliminary experiments and kept constant across image sets: DAPI, 5 ms; Cy5, 300 ms; Cy3, 95 ms; and brightfield, 26 ms. For inoculated ODMs, 20-slice z-stacks with sample-specific step sizes were acquired in all four channels for each FoV.

## 3 RESULTS

We established an experimental workflow using human duodenum-derived intestinal ODMs to investigate mono- and co-colonization by *C. albicans* and *C. auris*. Live-cell imaging enabled time-resolved observation of fungal colonization, while subsequent FISH provided species-resolved information on spatial organization (Figure 1).

**Figure 1:**
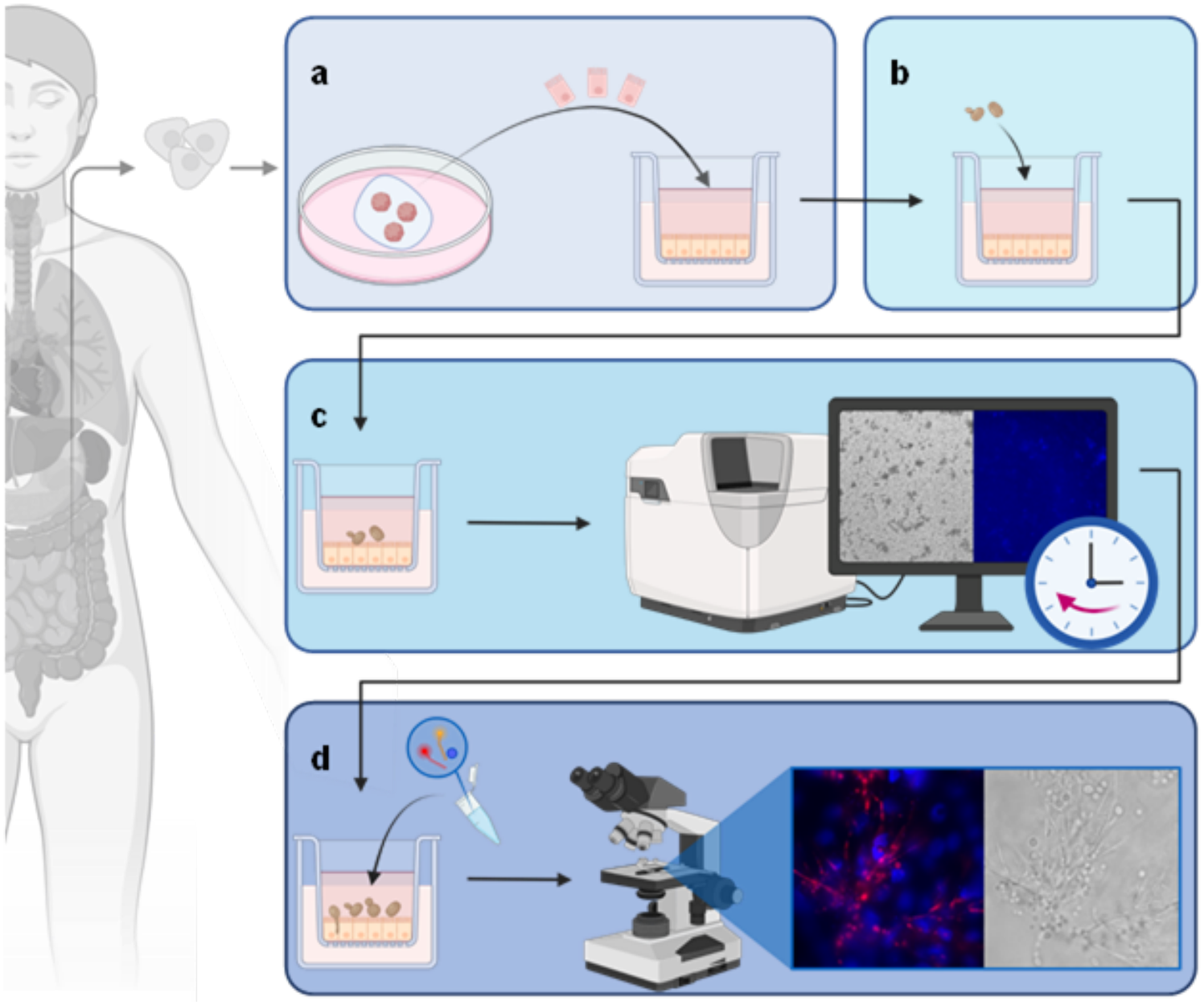
Experimental workflow for visualization of mono- and co-colonization of human duodenum-derived intestinal organoid-derived monolayer by *C. albicans* and *C. auris*. a) Organoids were dissociated into single cells and seeded onto cell culture inserts to generate confluent organoid-derived monolayer (ODM). b) After 10–12 days of cultivation, ODMs were inoculated with fungal cells. c) Colonization dynamics were monitored by live-cell imaging, including brightfield and fluorescence, for up to three days. d) Following live-cell imaging, monolayers were fixed and analyzed by fluorescence *in situ* hybridization using strain-specific probes.

### 3.1 *C. albicans* and *C. auris* proliferate on the human-derived intestinal epithelial model without compromising barrier integrity

Fungal growth kinetics in ODM-specific medium without epithelial cells were determined by measuring optical density (OD) at 600 nm over time under identical starting conditions. In monoculture, *C. albicans* entered the exponential growth phase at *t_log_*___*_start_* = 14.57 hours post inoculation (h.p.i.) and remained in exponential growth until *t_log_*___*_end_* = 21.30 h.p.i.. For *C. auris*, the exponential growth phase extended from *t_log_*___*_start_* = 15.57 to *t_log_*___*_end_* = 26.53 h.p.i.. In co-culture, exponential growth was observed from *t_log_*___*_start_* = 15.07 to *t_log_*___*_end_* = 23.57 h.p.i.. Fungal proliferation continued beyond the identified exponential growth phases until the end of the experiment (Figure 2a). Measurements were performed in three independent biological replicates with three technical replicates each. Detailed growth-kinetics analyses are shown in Supplementary Figures S1, S2, and S3.

**Figure 2:**
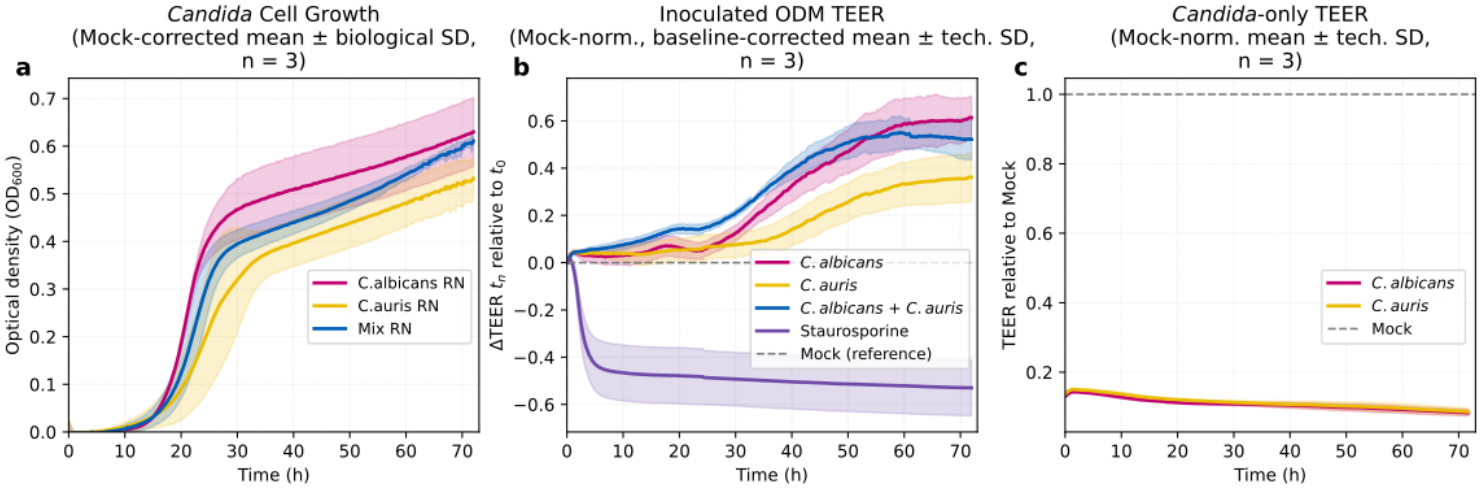
*C. albicans* and *C. auris* proliferate in ODM-specific medium without inducing epithelial barrier collapse. a) Growth kinetics of *C. albicans*, *C. auris*, and both species in co-culture in ODM-specific medium. *C. albicans* showed a log-phase between *t_log_*___*_start_* = 14.57 and *t_log_*___*_end_* = 21.30 hours post inoculation (h.p.i.), *C. auris* between *t_log_*___*_start_* = 15.57 and *t_log_*___*_end_* = 26.53 h.p.i., and the co-culture between *t_log_*___*_start_* = 15.07 and *t_log_*___*_end_* = 23.57 h.p.i.. OD_600_ values were baseline-corrected by subtraction of the corresponding non-inoculated medium control. Data represent three independent biological replicates with three technical replicates each. b) TEER of ODMs inoculated with *C. albicans*, *C. auris*, or both species, normalized to the corresponding mock control and baseline-corrected by the initial normalized value at *t*_0_. Staurosporine treatment served as a positive control for barrier disruption. Lines represent mean values and shaded areas indicate SD. Data represent three technical replicates per condition. c) Technical control of TEER measurements using *C. albicans* and *C. auris* cultivated on cell culture inserts in the absence of epithelial cells to assess potential electrical artifacts caused by fungal biomass. Values were normalized to the corresponding non-inoculated monolayer, serving as mock control. Lines represent mean values and shaded areas indicate SD. The control experiment was performed once with three technical replicates per condition.

Epithelial barrier function was monitored using automated impedance spectroscopy, with transepithelial electrical resistance (TEER) used as a measure of barrier integrity, during colonization with *C. albicans*, *C. auris*, or both species. Non-inoculated ODMs served as mock controls, while staurosporine-treated ODMs served as a positive control for barrier disruption. In the underlying absolute measurements, TEER increased from approximately 100 to 190 Ω*·* cm^2^ for *C. albicans*, from approximately 90 to 135 Ω*·* cm^2^ for *C. auris* and from approximately 30 to 70 Ω*·* cm^2^ during co-culture. Staurosporine treatment caused a rapid decrease in TEER to approximately 10 Ω*·* cm^2^ within the first 10 h, confirming disruption of the epithelial barrier. For comparison between conditions, TEER values were normalized to the corresponding mock controls and baseline corrected in Figure 2b and Figure S4c and d.

As a technical control, *C. albicans* and *C. auris* were cultivated on cell culture inserts in the absence of epithelial cells to exclude the possibility that fungal biomass alone altered the impedance-based TEER measurement. Neither fungal monocultures produced a comparable increase in TEER relative to the corresponding mock controls (Figure 2c), indicating that the changes observed in colonized ODMs were not solely attributable to electrical artifacts caused by fungal cells on the insert membrane.

### 3.2 Live-cell imaging reveals dynamic co-colonization by *C. albicans* and *C. auris* on intestinal epithelial monolayers

Live-cell imaging was used to monitor colonization of duodenal intestinal ODMs with *C. albicans*, *C. auris*, or both species for up to 72 h (Figure 3). The epithelial monolayers appeared as heterogeneous structures in the background, while fungal cells were initially observed as small, discrete structures. In monocultures, Calcofluor white (CFW) fluorescence was used to distinguish fungal cells from the epithelial monolayer.

**Figure 3:**
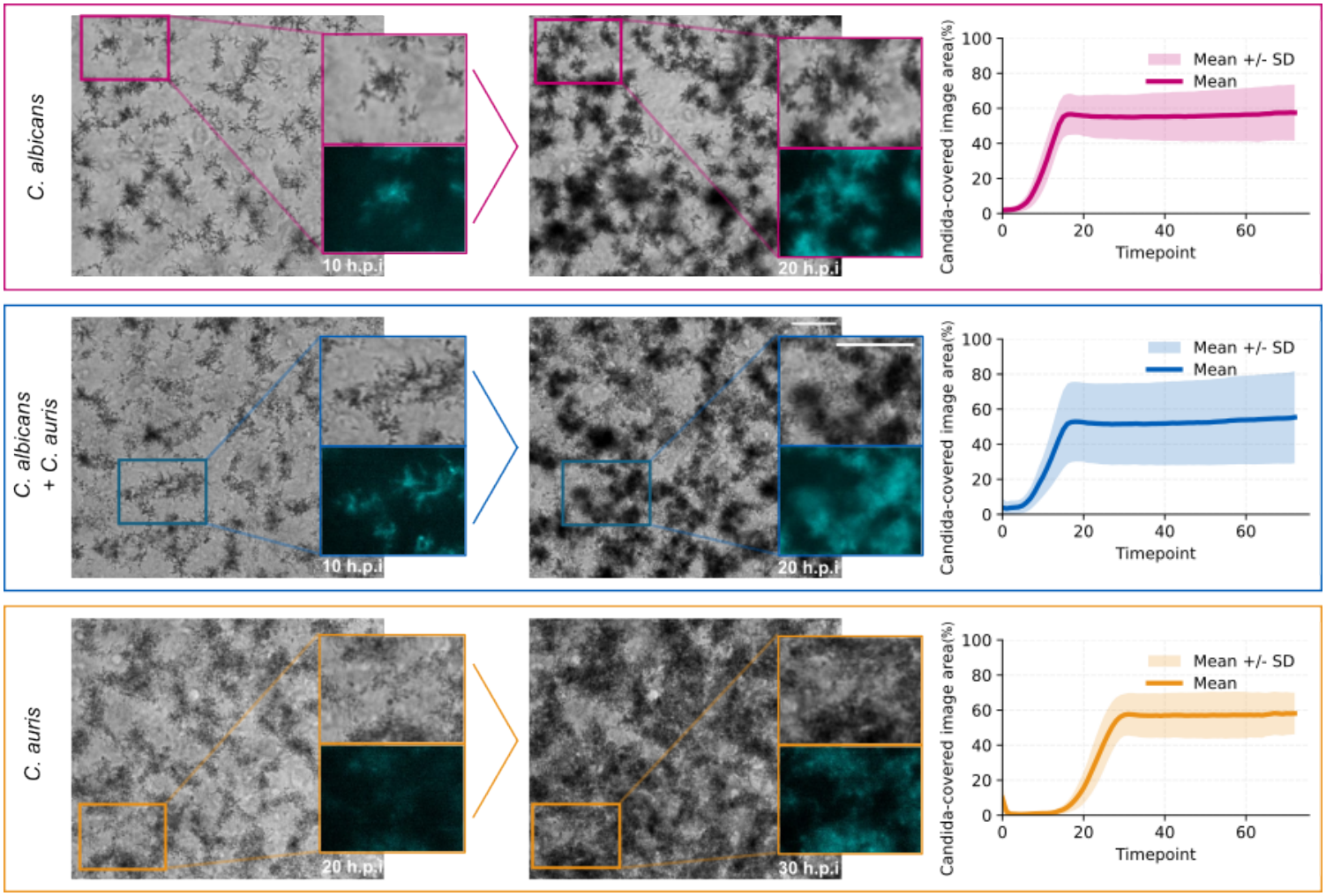
Live-cell imaging reveals fungal proliferation and aggregation during mono- and co-colonization of duodenum-derived intestinal organoid-derived monolayers. ODMs were inoculated with *C. albicans*, *C. auris*, or both species at MOI of 0.1 and monitored for three days. Calcofluor white (CFW) fluorescence was used to distinguish fungal cells from the epithelial monolayer. Representative images of *C. albicans* monocultures and co-cultures are shown at 10 and 20 hours post inoculation (h.p.i.), while representative images of *C. auris* monocultures are shown at 20 and 30 h.p.i.. Insets show a magnified field of view (FoV) for brightfield and fluorescence channels. Scale bar, 200 *µ*m. Plots show the percentage of *Candida*-covered image area quantified from fluorescence images of live CFW-stained cells over time as mean *±* SD from five technical replicates per condition, with one FoV analyzed per well.

Progressive fungal proliferation and aggregation were observed under all conditions, resulting in enlargement of initially small fungal clusters over time. During prolonged incubation, increasing fungal coverage of the epithelial monolayer was observed (Supplementary Figure S6). Quantification of the *Candida*-covered image area based on fluorescence images of live CFW-stained *Candida* cells confirmed the time-dependent increase in fungal colonization shown in Figure 3.

### 3.3 *C. albicans* and *C. auris* exhibit distinct morphological transitions during intestinal colonization

Furthermore, changes in fungal morphologies were observed over time. To visualize *C. albicans* during co-colonization, only *C. albicans* cells were prestained with CFW before inoculation of the ODMs, whereas *C. auris* remained unstained. During colonization, *C. albicans* exhibited morphological heterogeneity, with yeast cells, hyphal structures and pseudohyphae. *C. auris* showed yeast cells, pseudohyphae and enlarged cells during the experiment (Figure 4).

**Figure 4:**
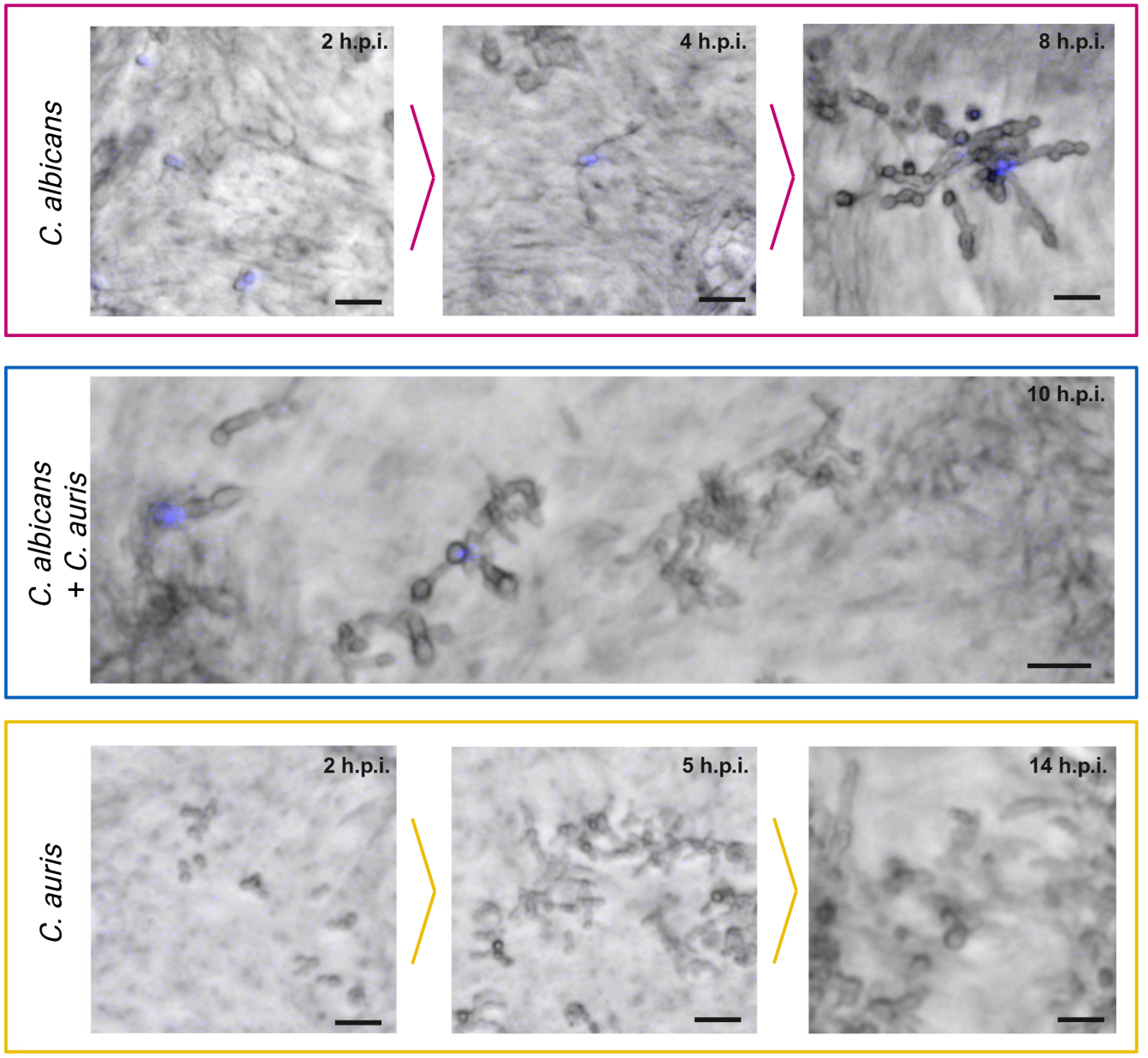
Potential development of disease-associated phenotypes during mono- and co-colonization of *C. albicans* and *C. auris* on organoid-derived monolayer (ODM) was demonstrated by live-cell imaging. *C. albicans* was pre-stained with Calcofluor white and displayed yeast cells (top left, 2 hours post inoculation (h.p.i.)), hyphae (top center, 4 h.p.i.) and pseudohyphae (top right, 8 h.p.i.). *C. auris* displayed yeast cells (bottom left, 2 h.p.i.), pseudohyphae (bottom center, 5 h.p.i.) and enlarged, rounded cells (bottom right, 14 h.p.i.). Mentioned morphologies can also be observed in co-cultivations with both strains on ODM (representative image in second row, 10 h.p.i.). Scale bar, 20 *µ*m.

### 3.4 Species-specific FISH reveals mixed clusters of *C. albicans* and *C. auris* on colonized intestinal ODMs

Species-specific FISH was used to resolve the spatial distribution of *C. albicans* and *C. auris* during co-colonization of intestinal ODM. The combination of the Can317-Cy5 probe, used to detect *C. albicans*, and the newly developed *C. auris*-specific Cau651e-Cy3 probe enabled differentiation of both species within mixed fungal communities. After 72 h.p.i., mixed clusters containing both species were detected on the apical surface of the epithelial monolayer. High-magnification imaging further revealed intermingled *C. albicans* and *C. auris* signals within individual clusters (Figure 5).

**Figure 5:**
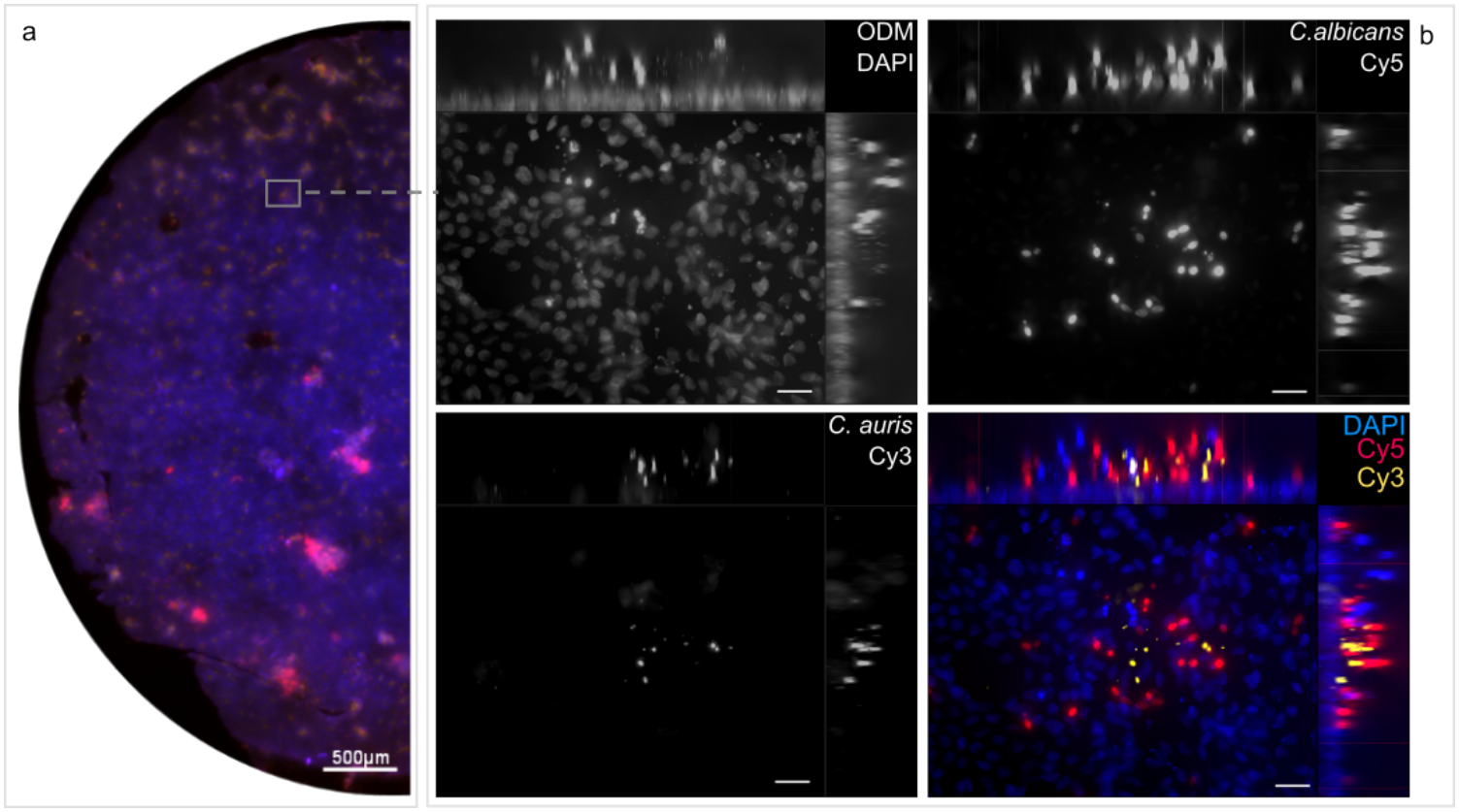
Species-specific FISH reveals mixed clusters of *C. albicans* and *C. auris* on intestinal duodenal organoid-derived monolayer (ODM)s. a) Overview of a FISH-stained ODMs showing mixed fungal clusters on the apical surface after 72 hours post inoculation (h.p.i.). b) High-magnification imaging of a representative cluster showing DAPI staining, *C. albicans* detected with Can317-Cy5, *C. auris* detected with Cau651e-Cy3, and the merged fluorescence channels. Orthogonal views illustrate the spatial distribution of both species within the cluster. The experiment was performed in three independent biological replicates with three technical replicates per condition. Scale bars: 500 *µ*m (a) and 20 *µ*m (b). The figure shows one representative stained ODM overview and a representative field of view displayed as individual fluorescence channels and a merged image in maximum projection.

## 4 DISCUSSION

In the present study, we investigated the colonization of *C. albicans* and *C. auris* on a human-derived intestinal epithelial cell model. We show that both *Candida* species proliferate in ODM-specific medium and develop disease-associated phenotypes. Barrier function of the enterocyte-enriched epithelial layers remained intact, with increasing TEER during prolonged colonization with fungi. Using FISH with a *C. auris*-specific probe, we demonstrate the spatial proximity of both *Candida* species during colonization, indicating the potential for interaction.

Our duodenal ODM model was previously established to study host-pathogen interactions with the protozoan parasite *Giardia duodenalis*, enabling the reconstruction of a sequence of events associated with parasite-induced barrier disruption (Holthaus, Delgado-Betancourt, et al., 2021; Holthaus, Kraft, et al., 2022). In addition, the model was shown to be resistant against toxic effects of *Giardia* TY-S-33 medium or experimental anti-cancer compound beta-lapachone, which both were proven to be toxic for conventional cell lines such as Caco-2 cells (Holthaus, Kraft, et al., 2022; Rigamonti et al., 2025). These observations highlight potential advantages of primary epithelial models over immortalized cell lines for studying intestinal barrier responses. While Caco-2 cells can form highly resistant intestinal epithelial barriers with baseline TEER values *≥* 1000 Ω *·* cm^2^ and display limited cellular diversity, the primary ODMs used here represent an enterocyte-rich intestinal epithelium and exhibit baseline resistances of approximately 50 to 250 Ω*·*cm^2^, which more closely resemble values reported for native duodenal tissue (Weiß et al., 2022; Yamashita et al., 2021). Organoid-derived cultures can, however, be differentiated into multiple intestinal epithelial cell types depending on the applied differentiation conditions. These characteristics support the use of this model to study *Candida* colonization in the context of a human intestinal epithelial barrier.

Building on this, we established a descriptive workflow combining complementary readouts, including live-cell imaging, TEER measurements, selective fungal staining, and end-point FISH. By combining live-cell imaging with end-point FISH, the workflow links dynamic observation during colonization with species-specific spatial information after fixation. This enterocyte-enriched intestinal system therefore provides a controlled platform to examine whether and how *C. albicans* and *C. auris* proliferate, persist, and spatially organize on the intestinal epithelium. However, these findings alone are insufficient to establish the intestine as a primary reservoir of *C. auris*.

Our workflow addresses the previously unresolved reservoir biology of *C. auris* within the human host. Although the skin has been proposed as an important reservoir (Proctor, Drummond, et al., 2023; Proctor, Dangana, et al., 2021; Zhu et al., 2020), GI tract colonization may be a source for systemic infections and ongoing skin contamination contributing to transmission and adverse outcomes (Proctor, Sansom, et al., 2025; Schelenz et al., 2016). The gut has therefore been discussed as a potential *C. auris* reservoir (Jeffery-Smith et al., 2018; Piatti et al., 2022). This hypothesis has been supported by the findings of preliminary studies in both immunocompromised and immunocompetent mouse models (Abe et al., 2020; Simantirakis and MacCallum, 2022). However, to our knowledge, coculture experiments of *Candida* species with primary, non-immortalized human intestinal epithelial models have not yet been reported.

Despite its uncertain status as a regular GI colonizer, *C. auris* was able to proliferate and persist under the same intestinal ODM conditions as *C. albicans*, a well-established colonizer of the human GI tract. Both species accumulated on the epithelial surface without inducing barrier collapse and displayed morphological plasticity. These similarities support the feasibility of intestinal epithelial colonization by *C. auris*, while not establishing the GI tract as a reservoir *in vivo*.

Within this coculture system, colonization is assessed alongside barrier integrity and epithelial responses. Both *C. albicans* and *C. auris* proliferated under ODM-compatible conditions. To prevent pH fluctuations of the ODM medium, which can alter fungal growth and morphology (Vylkova et al., 2011),initial cultures without CO_2_ were transitioned to 5% CO_2_ supplementation for all subsequent colonization experiments.

In line with previous reports, colonization proceeded without barrier collapse. Non-inoculated ODMs maintained physiological resistances (100 to 150 Ω*·* cm^2^), matching reported organoid values (Srinivasan et al., 2015; Yamashita et al., 2021). During incubation, TEER increased specifically in inoculated monolayers, whereas non-inoculated or staurosporine-treated controls showed no such increase. Control experiments with fungi cultured on cell culture inserts without epithelial cells confirmed that this TEER increase was not a physical artifact of fungal cell accumulation. Together with microscopic observation of confluent monolayers, these findings indicate that the epithelial barrier remained intact and that the TEER increase was *Candida*-epithelium-dependent.

Importantly, hyphal formation does not necessarily imply extensive intestinal barrier disruption *in vivo*. Although *C. albicans* can form invasive hyphae and cause epithelial damage in enterocyte-based *in vitro* models, hyphal invasion of intestinal tissue has rarely been observed in murine studies. This discrepancy suggests that additional host- and environmental factors influence whether intestinal colonization progresses to tissue invasion and subsequent translocation (Jacobsen, 2023).

The TEER increase may reflect an active epithelial defense response, potentially altering intercellular junctions to restrict translocation (Goyer et al., 2016). Although speculative and requiring functional validation, literature suggests enterocytes employ several mechanisms to limit early fungal stress (Gow et al., 2011; Sprague, Schille, Allert, et al., 2024; Westman et al., 2022; Lachat et al., 2022; Moyes et al., 2016). Host cells might counteract candidalysin-induced pore formation via calcium-dependent membrane repair (e.g., ESCRT-III-mediated shedding) or by activating protective signaling pathways (such as NF-*κ*B and MAPK) that stabilize junctions against paracellular passage (Sprague, Schille, Allert, et al., 2024; Westman et al., 2022). Epithelial cells can also isolate invading hyphae within protective invasion pockets to restrict cell lysis and penetration (Sprague, Schille, Allert, et al., 2024; Lachat et al., 2022; Moyes et al., 2016). Taken together, the maintained monolayer integrity and *Candida*-associated increase in TEER suggest that this workflow supports prolonged mono- and co-colonization experiments in the presence of an intact and responsive epithelial barrier. This provides a basis for investigating longer-term host–fungal interactions and species-specific effects during intestinal colonization.

This stable epithelial context enabled spatial and temporal observation of fungal morphogenesis, a key determinant of pathogenicity, although morphological transition alone does not necessarily indicate epithelial invasion or barrier disruption. During early colonization, *C. albicans* transitioned from hyphal structures to pseudohyphae and yeast forms. This shift likely balances niche colonization (filamentous growth) with dissemination and environmental adaptation (yeast forms) (Liang et al., 2024; Sprague, Schille, Lange, et al., 2025), potentially regulated by nutrient depletion, cell density, or quorum-sensing molecules like farnesol (Atriwal et al., 2021). In contrast, *C. auris* transitioned from yeast to aggregates and occasional pseudohyphae, matching established morphological descriptions (Borman, Szekely, and E. M. Johnson, 2016; Garcia-Bustos, Pemán, et al., 2022). Recent work further showed nutrient-dependent heterogeneity in *C. auris* adhesion and filamentation and suggested that such phenotypic heterogeneity may facilitate adaptation to different host environments (Tedja et al., 2026). These observations show that the workflow can capture virulence-associated phenotypes directly on the epithelial surface.

The combination of live-cell imaging and end-point FISH proved highly valuable for co-colonization assays. Live-cell imaging allowed monitoring colonization dynamics, while end-point FISH enabled species-specific localization after fixation (Van Genechten, Van Dijck, and Demuyser, 2021). This differentiation is crucial, as morphology alone is insufficient to reliably distinguish *C. albicans* and *C. auris* in mixed fungal communities. FISH resolved both species co-aggregating in close proximity on the ODM surface. This spatial association is particularly relevant given that co-infection of *C. albicans* and *C. auris* synergistically increases lethality *in vivo* compared to *C. auris* alone (Janeczko and Skrzypek, 2025). These mixed aggregates may represent shared colonization foci, establishing a basis for exploring interspecies interactions.

Several methodological and biological limitations need to be considered when interpreting these findings. The present study should be understood as a descriptive colonization and imaging workflow rather than a functional analysis. The observed increase in TEER suggests alterations in barrier behavior during colonization. However, the cellular basis of these alterations remains to be investigated. Similarly, the observed hyphae-like structures and aggregates represent virulence-associated phenotypes, but do not by themselves demonstrate functional virulence activation, invasion, or secreted virulence factor activity. Co-localization of *C. albicans* and *C. auris* within co-aggregates demonstrates close spatial association, but does not prove active or metabolic interaction. CFW pre-staining was useful for live tracking, but the staining remains associated with initially labeled fungal cells (Assis et al., 2022) and may become difficult to interpret when aggregates grow, overlap or disintegrate. FISH staining is influenced by physiological state, rRNA content of the cell and cell wall structure. Hyphal or hyphae-like structures showed heterogeneous fluorescence signals, consistent with previous observations (Rickerts et al., 2011). Additionally, cell wall mannosylation and aggregation of *C. auris* can limit probe accessibility (Garcia-Bustos, Cabanero-Navalon, et al., 2021; Horton et al., 2021). Hence, weak signals in dense structures do not necessarily indicate fungal absence. Quantifying these features through future automated image analysis would improve characterization. Finally, this reductionist ODM model lacks *in vivo* components such as immune cells, resident microbiota, and mucosal complexity.

These limitations guide future system extensions. The compartmentalized cell culture insert setup allows separate sampling of apical and basolateral chambers. This enables future compartment-specific profiling of fungal translocation rates, secretome kinetics, and epithelial cytokine release. Future studies can incorporate tight junction immunostaining, host-response assays, specific fungal mutants, immune cells, bacterial members of the anaerobic microbiota, isolation of distinct fungal morphotypes for functional analysis, antifungal treatments and decolonization strategies, or patient-derived ODMs.

In summary, we established a *Candida* infection workflow based on live monitoring of *Candida* mono- and co-colonization on a human-derived duodenal ODM infection model. By combining live-cell imaging, impedance-based epithelial barrier measurements and species-specific end-point FISH, the workflow provides insights into fungal colonization dynamics, barrier behavior, virulence-associated morphology and mixed-species spatial organization in a human-derived intestinal epithelial context. Importantly, the system supports prolonged colonization while maintaining epithelial barrier integrity, enabling the study of dynamic host-fungal and fungal-fungal interactions over extended periods. It therefore provides a versatile platform for future functional and mechanistic studies of *Candida* colonization, interspecies interactions and epithelial responses.

### 4.1 Permission to use copyrighted material

## 5 ACKNOWLEDGMENTS

We thank Emily Korsch, Jumana Ibrahim-Bacha and Gudrun Kliem for their support with organoid-derived monolayers.

Furthermore, we thank Ilka McCormik Smith and Jasmin Gerkrath for excellent technical and logistical support.

We would like to thank Prof. Dr. Susanne Krug (Charité – Universitätsmedizin Berlin, Germany) for providing the original organoid samples.

This research received no specific grant from any funding agency in the public, commercial, or not-for-profit sectors.

## 6 DATA AVAILABILITY STATEMENT

Experimental data are available from the authors by request.

## Glossary

C. albicans: Candida albicans. 1–3, 5–18
C. auris: Candida auris. 1–3, 5–18
CFW: Calcofluor white. 6, 11–13, 18
Cy3: Cyanine 3. 7, 8
Cy5: Cyanine 5. 8
DAPI: 4^′^,6-diamidino-2-phenylindole. 7, 8, 14
ECM: extracellular matrix. 4
FISH: fluorescence in situ hybridization. 1, 3, 7–9, 13–15, 17, 18
FoV: field of view. 6–8, 12
GI: gastrointestinal. 1, 2, 15, 16
h.p.i.: hours post inoculation. 9–14
MOI: Multiplicity of infection. 5, 12
OD: optical density. 9, 11
ODM: organoid-derived monolayer. 1, 3–6, 8–18
ODMs: organoid-derived monolayers. 3–6, 8, 14, 15
P/S: penicillin/streptomycin. 4
PBS: Phosphate buffered saline. 5–8
PFA: Paraformaldehyde. 7, 8
rpm: Revolutions per minute. 5
rRNA: ribosomal RNA. 7, 18
TEER: transepithelial electrical resistance. 3, 4, 6, 10, 11, 14–17
YPD: yeast peptone dextrose. 5, 7

