## Supplemental for "Insights into Colonization Dynamics of Human Gut with *C. auris* and *C. albicans*"

### 1 Supplemental material

Table S1: Composition of organoid and organoid-derived monolayer-growth medium

| **Reagent** | **Final Concentration** |
| --- | --- |
| L-WRN (Wnt-3A / R-Spondin / Noggin) conditioned medium [1] | 50 % (v/v) |
| R-Spondin conditioned medium [2] | 20 % (v/v) |
| Noggin conditioned medium [3, 4] | 10 % (v/v) |
| Advanced DMEM/F-12 | 1× |
| human EGF | 50 ng/mL |
| HEPES | 1 mM |
| Stable Glutamate | 2 mM |
| Penicillin | 100 U/mL |
| Streptomycin | 100 $\mu$g/mL |
| SB202190 | 10 $\mu$M |
| A83-01 | 500 nM |
| Nicotinamide | 10 mM |
| N-Acetylcysteine | 1 mM |
| NCS21 | 1× |
| Biotin | 250 ng/mL |
| B27 | 1× |
| Y-27632 (ROCK1 inhibitor) | 10 $\mu$M |
| N2 | 1× |

Table S2: Composition of organoid-derived monolayer-differentiation medium

| **Reagent** | **Final Concentration** |
| --- | --- |
| Advanced DMEM/F12 | 50 % (v/v) |
| RSpondin [2] | 20 % (v/v) |
| Noggin [3, 4] | 10 % (v/v) |
| HEPES | 1 mM |
| Stable Glutamate | 2 mM |
| Penicillin | 100 U/mL |
| Streptomycin | 100 $\mu$g/mL |
| NCS21 | 1× |
| N2 | 1× |
| Nicotinamide | 10 mM |
| N-Acetylcysteine | 1 mM |
| Biotin | 250 ng/mL |
| human EGF | 50 ng/mL |

Table S3: Sequences and Tags of fluorescence *in situ* hybridization-probes used

| **Name** | **Sequence** | **Fluorophore** | **Specificity** |
| --- | --- | --- | --- |
| Can317 [5] | CAC GTA CTT TTT CAC TCT C | Cy5 | *C. albicans* and *C. glabrata* |
| Cau651e | GAT TCA AGC GTG CGC CTG | Cy3 | *C. auris* |
| EUK516 | ACC AGA CTT GCC CTC C | Cy3 | eukaryotic cells |
| Panfungal PNA [6] | TAC TTG TGC GCT ATC GGT | Cy3 | panfungal |
| nonEUB | ACT CCT ACG GGA GGC AGC | Cy3 | nonsense |

Table S4: Composition of fluorescence *in situ* hybridization (FISH)-hybridisation buffer

| **Reagent** | **Final Concentration** |
| --- | --- |
| SET-Buffer | 5$\times$ |
| Dextran | 10 % (v/v) |
| BSA | 0.2 % (v/v) |
| polyadenosine | 0.1 mg/mL |
| Salmon DNA | 20 $\mu$g/mL |
| SDS | 0.02 % (v/v) |

Table S5: Composition of 25$\times$ SET Buffer

| **Reagent** | **Final Concentration** |
| --- | --- |
| Sodium chloride | 3.75 M |
| EDTA | 25 mM |
| Tris (pH=7.8) | 0.5 M |

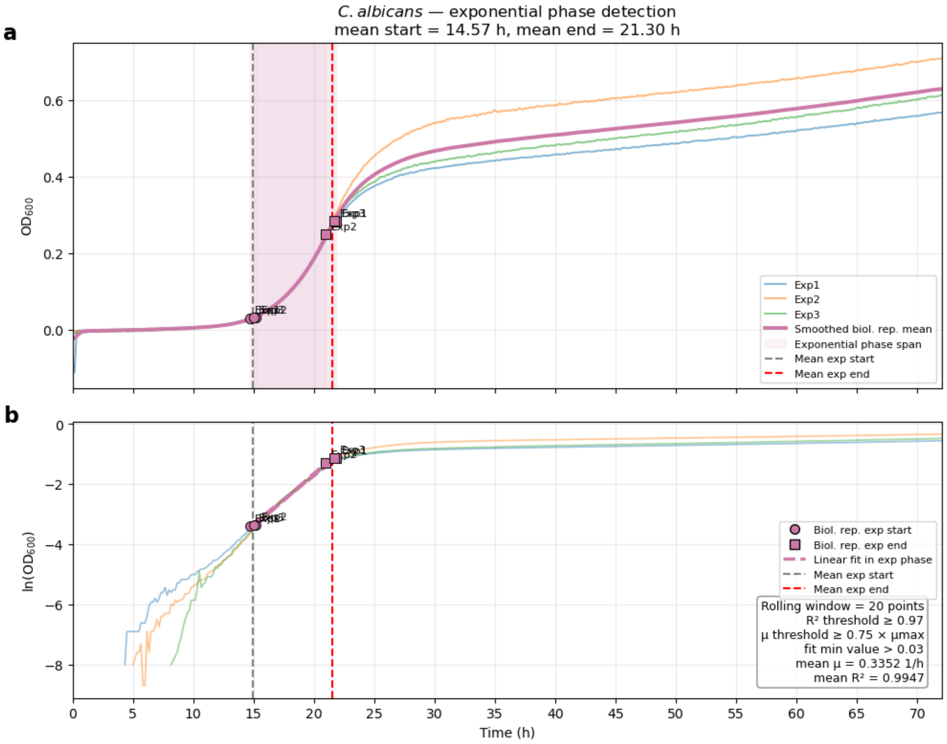


Figure S1: **Calculation of start and end of exponential growth phase of *C. albicans***. a) Start and end points of the exponential growth phase were defined as the first and last time points of the identified exponential growth interval of the mean of three technical replicates within a biological replicate. The mean start and end points were then calculated across biological replicates. Based on this analysis, the log phase of *C. albicans* ranged from 14.57 to 21.30 hours post inoculation. b) The exponential growth interval was determined using rolling-window linear regressions of $\ln(OD_{600})$ versus time. Windows were classified as exponential when $R^2 \geq 0.97$ and the slope reached at least 75% of the maximum rolling-window slope. Consecutive qualifying windows were merged to obtain the final exponential growth phase.

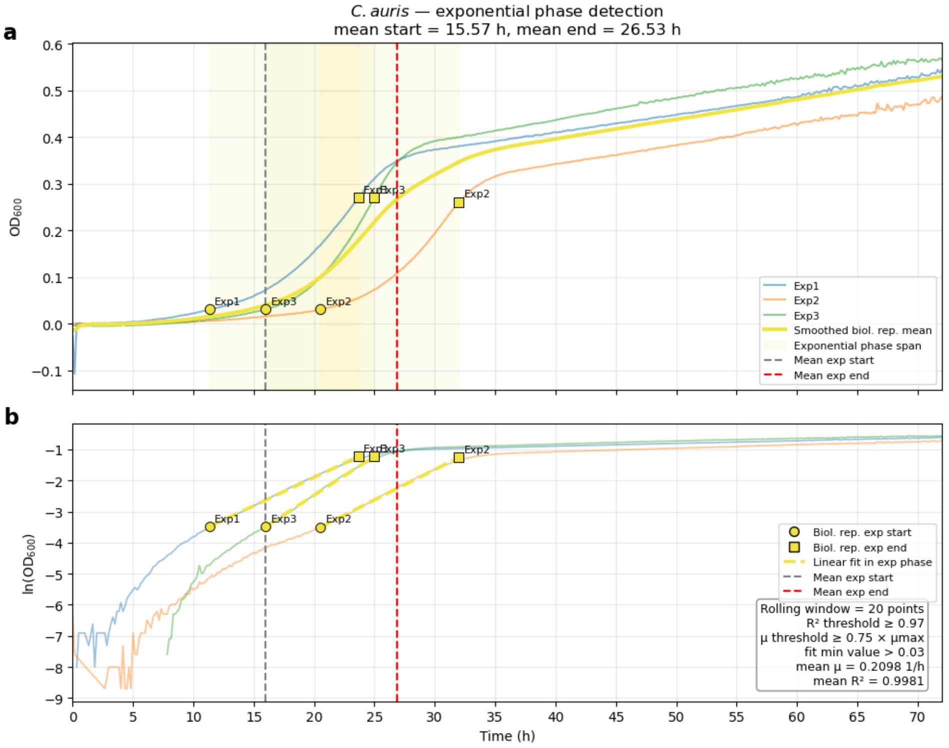


Figure S2: **Calculation of start and end of exponential growth phase of *C. auris***. a) Start and end points of the exponential growth phase were defined as the first and last time points of the identified exponential growth interval of the mean of three technical replicates within a biological replicate. The mean start and end points were then calculated across biological replicates. Based on this analysis, the log phase of *C. auris* ranged from 15.57 to 26.53 hours post inoculation. b) The exponential growth interval was determined using rolling-window linear regressions of $\ln(OD_{600})$ versus time. Windows were classified as exponential when $R^2 \geq 0.97$ and the slope reached at least 75% of the maximum rolling-window slope. Consecutive qualifying windows were merged to obtain the final exponential growth phase.

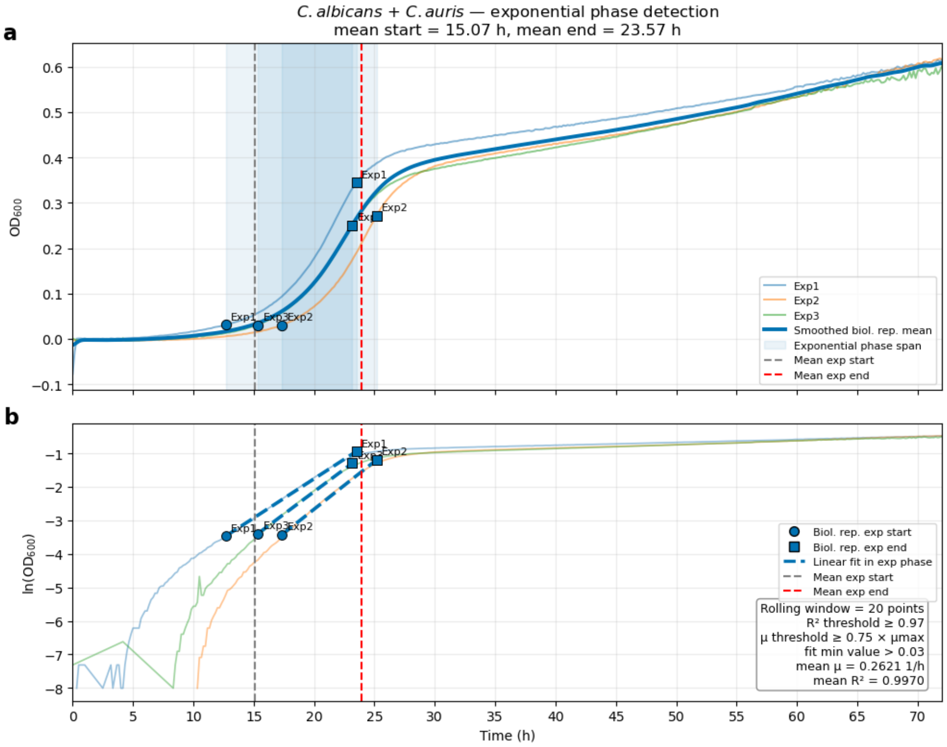


Figure S3: **Calculation of start and end of exponential growth phase of *C. albicans* and *C. auris***. a) Start and end points of the exponential growth phase were defined as the first and last time points of the identified exponential growth interval of the mean of three technical replicates within a biological replicate. The mean start and end points were then calculated across biological replicates. Based on this analysis, the log phase of the co-cultures ranged from 15.07 to 23.57 hours post inoculation. b) The exponential growth interval was determined using rolling-window linear regressions of $\ln(OD_{600})$ versus time. Windows were classified as exponential when $R^2 \geq 0.97$ and the slope reached at least 75% of the maximum rolling-window slope. Consecutive qualifying windows were merged to obtain the final exponential growth phase.

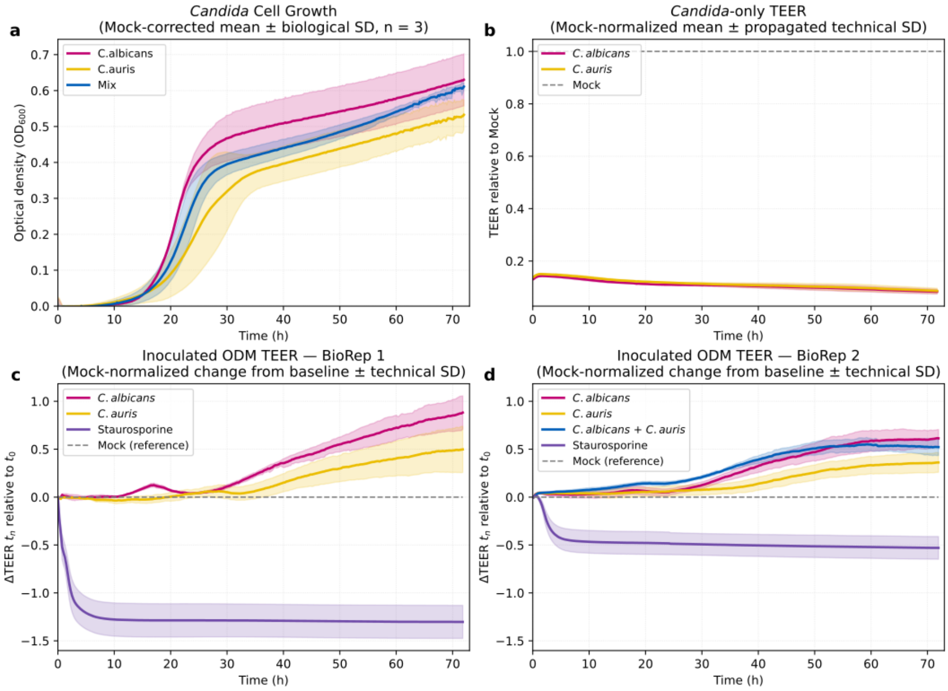


Figure S4: **Growth kinetics and replicate-specific analysis of epithelial barrier integrity.** a) Growth kinetics of *C. albicans*, *C. auris* and both species in co-culture in ODM-specific medium. $OD_{600}$ values were corrected by subtracting the corresponding time-matched medium control. Data represent mean ± biological SD across three independent biological replicates. b) TEER measurements of fungal cultures in the absence of epithelial cells, normalized to the corresponding non-inoculated epithelial monolayer control (mean ± propagated technical SD, $n_{\text{tech}} = 2$). c, d) Separate TEER analysis of inoculated ODMs from two independent biological experiments. Values were normalized to the corresponding time-matched mock mean and subsequently baseline-corrected by subtracting the $t_0$ from $t_n$ of each technical replicate. Staurosporine served as a positive control for epithelial barrier disruption. Lines represent mean values and shaded areas indicate technical SD across two to three retained technical replicates per condition. The co-culture condition was included only in the second biological experiment (d).

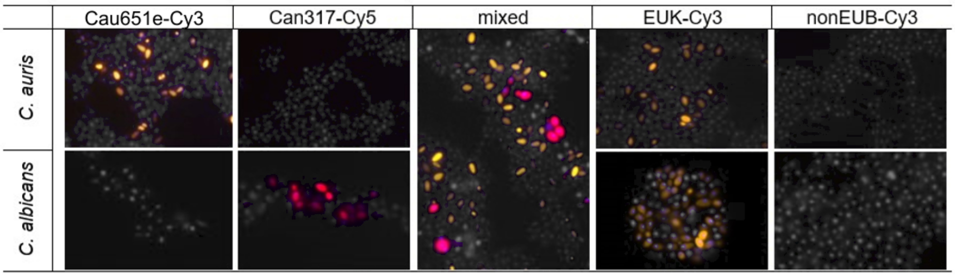


Figure S5: **Cau651e specifically hybridizes with *C. auris* and enables species-specific spatial analysis in co-cultures.** Cau651e-Cy3 was designed to detect *C. auris* (yellow) and showed no unspecific signal with *C. albicans*. Conversely, Can317-Cy5, used to detect *C. albicans* (red), showed no signal with *C. auris* under the tested conditions. Both probes were applied simultaneously (“mixed”) to demonstrate differentiation of the two species in co-culture. EUK516-Cy3 served as a positive control (yellow), whereas nonEUB-Cy3 served as a negative control (yellow). Candida nuclei were counterstained with DAPI and are shown in gray.

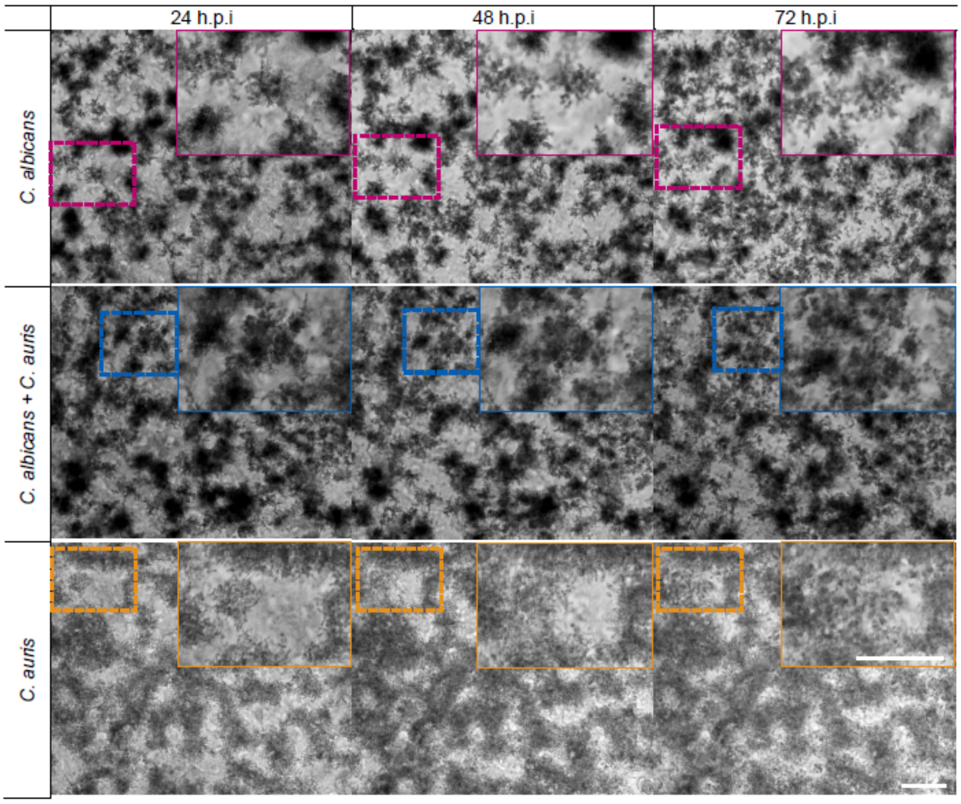


Figure S6: **Proliferation of fungal cells on organoid-derived monolayer over a period of three days results in increasing fungal coverage of the monolayer.** *C. albicans* and *C. auris* show persistent proliferation and aggregation throughout the course of the experiment for up to 72 hours post inoculation (h.p.i.), whereas the integrity of the monolayer remains preserved. Scale-bar represents 200 $\mu$m.
